# Novel Small Molecule Inhibitors of a Fungal Lipid Transfer Protein Block *Nakaseomyces glabratus* Growth and Persistence *In Vitro*

**DOI:** 10.64898/2026.12.17.774956

**Authors:** Ashley N. Kidwell, Alexa M. Espitia, Sahiti Lanke, Katherine E. Popejoy, Carolyn L. Cannon

**Author notes:** Corresponding author: Carolyn Cannon. These authors contributed equally (Alexa M. Espitia, Sahiti Lanke, Katherine E. Popejoy).

## Abstract

Invasive fungal infections present a public health threat due to rising levels of multi-drug resistance with high mortality rates. Novel antimycotic drug development has been an area of active investigation with a recent emphasis on agents that target cellular trafficking processes. Targeting the lipid transfer protein Sec14 that participates in phosphoinositide signaling and Golgi trafficking offers a novel antimycotic strategy. Small molecule inhibitors (SMIs) of Sec14 were developed in *Saccharomyces cerevisiae* models and found to induce potent growth defects as competitive inhibitors of the native Sec14 ligand. Among pathogenic fungi, *Nakaseomyces glabratus* (formerly *Candida glabrata*) is the closest in phylogenetic homology to *S. cervisiae* and served as a suitable pathogenic yeast model to assess inhibitors of Sec14. In this study, novel SMIs were evaluated for antimycotic activity and confirmed to be fungistatic agents against *N. glabratus* CBS138 at a clinically relevant potency by CLSI M27 guidelines. *N. glabratus* retained MIC potency under 30 serial passages for SMIs C2 and C8, indicating no immediate concern for adaptive resistance *in vitro*. In addition, SMIs were found to inhibit virulence processes of *N. glabratus* including biofilm formation and extracellular protease activity. The phenotype of Sec14 blockade induced by SMIs was confirmed by transmission electron microscopy and vacuolar trafficking assays, which showed derangements of secretory and endocytic cargo. Furthermore, *in silico* molecular docking supported the mechanism of SMIs C2 and C8 as competitive inhibitors of the *N. glabratus* Sec14 lipid binding pocket. In sum, we demonstrate that novel SMIs of fungal Sec14 formulate a promising candidate antimycotic strategy with fungistatic, anti-biofilm, and anti-virulence properties.

## INTRODUCTION

Invasive candidiasis is the highest incident cause of invasive fungal infection, cited at a rate of 6-10 cases per 100,000 individuals in the United States.^1^ Once diagnosed, the mortality is staggering, cited as over 20% even with appropriate antimycotic therapy. Among survivors, the morbidities can be devastating including multiple organ failure with high levels of care including intensive care unit stay.^2,3^ *Candida* species, including *Nakaseomyces glabratus* (formerly *Candida glabrata*) constitute five out of the nineteen critical and high priority pathogens listed by the World Health Organization, emphasizing candidal infections as a public health crisis.^4^ Standard antimycotics which target the cell wall, cell membrane, or nucleic acid synthetic pathways^5^ are increasingly ineffective against modern drug-resistant invasive candidiasis cases. As life-threatening drug-resistant infectious fungi become pervasive in hospital settings, researchers are urged to study novel antimycotic targeting strategies.

Recent antimycotic studies have identified targets in cellular trafficking pathways, led by the clinical trials of occidiofungin^6,7^ (targets actin) and fosmanogepix^8,9^ (targets Gwt1, involved in glycosylphosphatidylinositol (GPI) anchor addition to proteins in the endoplasmic reticulum). While these leads have advanced to clinical studies, inhibiting cellular traffic through the Golgi apparatus is a novel approach in preclinical investigation. One emerging target is Sec14: a lipid transfer protein that exchanges phosphatidylcholine for phosphatidylinositol at the *trans*-Golgi apparatus to facilitate the production of phosphatidylinositol 4-phosphate (PI4P), a molecular stamp for sorting Golgi traffic.^10–12^ Secretory cargo subsequently contributes to many fungal life processes such as biofilm formation, virulence, and growth.^13,14^ Turbinmicin, a broad-spectrum antimycotic and anti-biofilm compound produced by the microbiome of the sea squirt, was the first hit to target Sec14 in pathogenic fungi. Sec14 inhibition by turbinmicin induced a phenotype of extracellular vesicle (EV) inhibition and EV cargo derangement which affects the mannan-glucan biofilm matrix.^15,16^ Yet before turbinmicin was identified, other studies strategized targeting *S. cerevisiae* Sec14 by small molecule inhibitors (SMIs) identified from broad chemical library screens.^17^ Using lead inhibitors of the nitrophenyl piperazinyl methanone (NPPM) chemotype as a scaffold, SMIs have been iteratively redesigned and confirmed to target Sec14 with high specificity given that SMIs fail to inhibit the closest known homologs of Sec14.^18^ Activity against pathogenic Sec14 proteins, such as *N. glabratus* Sec14 was also confirmed *in vitro*.^19^ To confirm the functional inhibition assay, NPPMs have been crystallized at high-resolution to the Sec14 target and are considered competitive inhibitors of the native ligand.^20^ Cellular effects elicited by NPPMs also reflect Sec14 inhibition phenotypes in *S. cerevisiae* including clear phosphoinositide pool dysregulation and Golgi trafficking defects.^18,19^ Hence, NPPMs formulate a suitable scaffold for development of a Sec14 inhibitor class.

While prior work has linked antimycotics and anti-biofilm agents to the Sec14 pathway, it is unknown how established Sec14-directed competitive inhibitors may modulate other virulence processes that depend on membrane sorting, such as protease activity, which is correlated to lethality and fungal burden in invasive infection.^21,22^ It is hypothesized that Sec14 inhibitors will attenuate Golgi-dependent GPI-linked virulence factors such as *N. glabratus* proteases *in vitro*.^23^

In this study, a set of optimized SMIs^24,25^ derived from previously reported NPPMs,^18–20^ lacking genotoxic nitro groups,^26^ were evaluated for candidate antimycotic potential in the pathogenic yeast *N. glabratus*. As *N. glabratus* is close in phylogenetic homology to *S. cerevisiae*, it formed a feasible pathogenic model to test SMIs. Inhibitors were evaluated for activity by Clinical Laboratory Standards Institute (CLSI) M27 Minimal Inhibitory Concentration (MIC), growth inhibition, biofilm inhibition, and protease activity inhibition assays. The phenotype of a Sec14 blockade was supported by transmission electron microscopy and pulse-chase vacuolar trafficking assays. Furthermore, *in silico* ligand docking supported the mechanism of SMIs as competitive inhibitors of the *N. glabratus* Sec14 lipid binding pocket. The study has established Sec14-directed SMIs as potent inhibitors of *N. glabratus* growth and persistence via biofilm inhibition and protease activity attenuation—a promising mechanistic insight to the antimycotic development pipeline.

## RESULTS

### Sec14-directed SMIs are fungistatic antimycotics *in vitro*

Prior studies quantified NPPM SMI inhibition properties and structure activity relationships using *in vitro* protein lipid transfer assays and *S. cerevisiae* growth metrics such as impact on doubling time.^18,19^ Yet as a candidate antimycotic strategy, SMIs must be validated against pathogenic fungi and placed in a translational context for inhibitory potency using standard clinical microbiology metrics. Thus, a targeted pool of SMIs, derived from the NPPM scaffold with the nitro group removed were screened *in vitro* against *N. glabratus* CBS138 (Supplementary Table 1-4). Tested derivatives focused on variations to the A ring of the SMI scaffold (Figure 1b) or modifications to the linker ketone between the A and C rings. It was found that the positioning of functional groups on the A ring was important to potency, with the *meta* and *para* positions showing higher potency. In addition, the linker ketone proved critical for inhibition, as derivatives linked by a sulfonyl group were ineffective. The identity of the *meta* and *para* functional groups was also important to potency, with the highest potency demonstrated by brominated and nitrile substituents. Derivatives with an amine group in the *meta* position of the A ring were ineffective. From this pool, two leads were chosen for further analysis, C2 and C8, differing only by the A ring *meta* group as either a nitrile or fluorine (Figure 1a, b).

**Figure 1.**
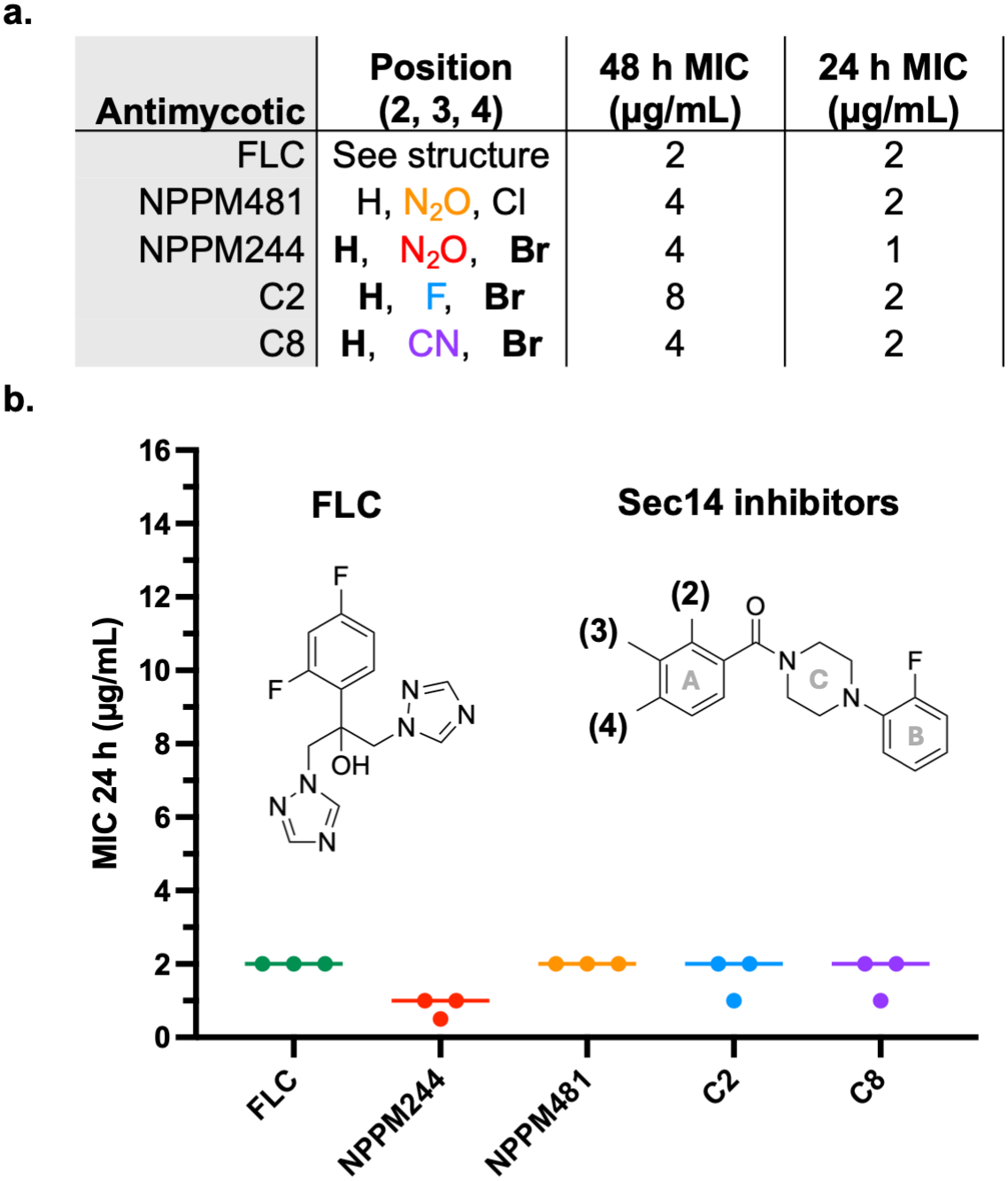
Sec14-directed small molecule inhibitors are potent antimycotics against *N. glabratus* CBS138. **a. MIC and MFC**. CLSI M27 Minimum Inhibitory Concentrations (MIC) at 24- and 48-hours incubation are shown for the tested antimycotics. **b. Structure and MIC comparison**. Antimycotic structure is shown including Sec14-directed antimycotics with functional groups labeled in panel a. MICs are plotted at 24 hours comparing Sec14-directed inhibitors to fluconazole. FLC, fluconazole; C#, Sec14-directed antimycotic code.

The two leads, along with the NPPM controls, were screened against *N. glabratus* CBS138 using CLSI M27 guidelines to achieve a clinical benchmark of potency. MICs against an azole-sensitive strain (CBS138) were potent, all below a 2 µg/mL threshold (Figure 1a, b). Minimal fungicidal concentrations (MFCs) were over the highest tested concentration, as all tested 64 µg/mL treatment groups had detectable growth after plating cultures on drug-free agar (Supplementary Table 2).

As CLSI M27 assay is semi-quantitative, an additional quantitative metric was used to confirm the fungistatic effect. An *in vitro* dose-dependent growth inhibitory assay was performed, quantified by an endpoint OD_600_ and colony forming unit (CFU) assay for the brominated potent compounds C2 and C8 with NPPM244 as a control. In Figure 2a, the OD_600_ of *N. glabratus* CBS138 measured at the endpoint was plotted as a function of the drug concentration with IC_50_ interpolated. In parallel, selected concentrations were plated for colony counting. The IC_50_ was lower for Sec14-directed SMIs, and there was a lower threshold of significance from mock by growth CFUs, indicating the potential for superiority to fluconazole in this model (Figure 2a, b). When the cell suspension was normalized by cell density, there was no meaningful differences in CFUs detected from mock at any concentration of fluconazole or SMI, further supporting no impact on cell viability (Figure 2c). These findings support the notion that Sec14-directed SMIs are fungistatic antimycotics.

**Figure 2.**
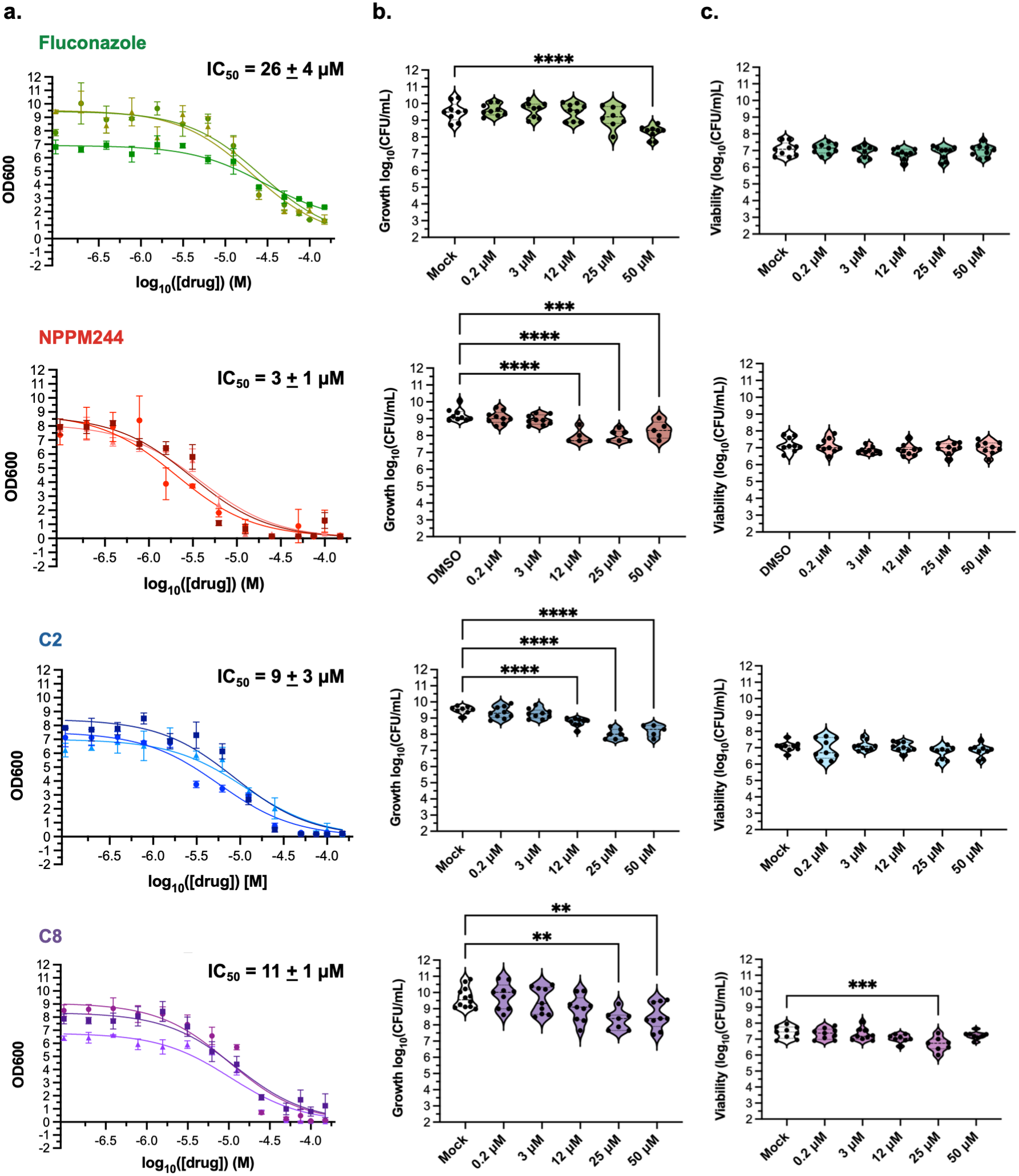
Potent Sec14-directed antimycotics show dose-dependent growth inhibition against *N. glabratus* CBS138, but no significant reductions in viability. **a. Growth as OD_600_.** Cell density of *N. glabratus* CBS138 was measured at the 48-hour endpoint and plotted as a function of concentration of drug. IC_50_ was interpolated using GraphPad Prism. **b. Growth as colony forming units (CFU)**. At the 48-hour endpoint, *N. glabratus* CFUs were counted per treatment concentration compared to mock (DMSO) control. **c. Viability as CFUs.** At the 48-hour endpoint, the OD_600_ of *N. glabratus* was normalized among the groups to OD_600_ = 0.1. Then, CFUs were counted per group. One-way ANOVA with Dunnett’s correction for multiple comparisons was perfomed in GraphPad Prism. ** = p < 0.01, *** = p < 0.001, **** = p < 0.0001. C#, Sec14-directed antimycotic code.

*N. glabratus* CBS138 does not develop resistance to Sec14-directed SMIs by serial passage under sub-inhibitory challenge.

Adaptive resistance is a concern for novel antimycotics, as the target patient population is often immunocompromised and may require chronic prophylactic antimycotic treatment.^27,28^ Therefore, *N. glabratus* CBS138 was iteratively passaged under CLSI M27 dosing for C2 and C8 with the MICs tracked per passage. After 30 passages, there was no notable increase in MIC (Supplementary Figure 1), indicating that it may be difficult to adapt to SMI challenge. Thus, inhibiting the Sec14 target pathway is plausible to address the therapeutic needs of invasive fungal infection prophylaxis and treatment.

Sec14-directed SMIs inhibit *N. glabratus* biofilm formation.

While Sec14-directed SMIs were established as effective antimycotics *in vitro* in planktonic settings, community (biofilm) settings were further evaluated independently. Using polystyrene, silicone, and glass surface models, *N. glabratus* CBS138 biofilms were evaluated for biomass production and metabolic activity in the presence of antimycotic or SMI added after the adhesion period (90 min). Then, biofilms were allowed to grow to maturity until 48 hours. Sec14-directed SMIs along with fluconazole showed an attenuation of biofilm biomass and metabolic activity on a polystyrene plate model surface (Figure 3a, b). However, for silicone surfaces, only C8 showed attenuation of biofilm formation processes. Under brightfield microscopy, biofilm formation processes were inhibited under C8 and fluconazole treatment on glass slides (Figure 3c). Thus, Sec14-directed SMIs were established as inhibitors of *N. glabratus* biofilm formation on abiotic surfaces.

**Figure 3.**
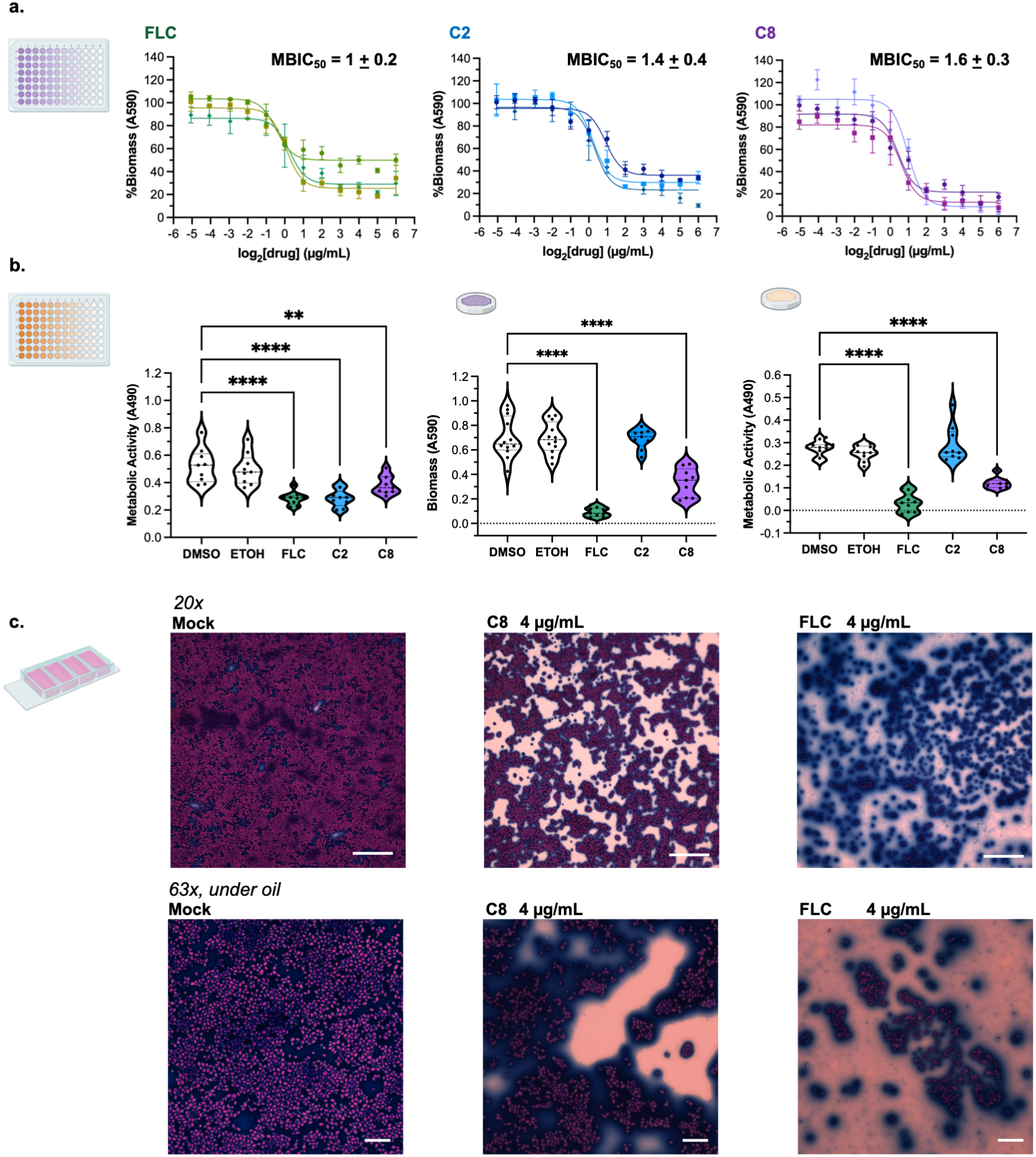
Sec14-directed antimycotics inhibit *N. glabratus* CBS138 biofilm formation. a. Minimum biofilm inhibitory concentration (MBIC_50_). %Biomass by crystal violet at A_590_ is reported as a function of antimycotic concentration. MBIC_50_ was interpolated using GraphPad Prism. **b. Quantitative biofilm biomass and metabolic activity**. Metabolic activity of biofilms formed in 96-well polystyrene plates under antimycotic challenge of 2 µg/mL are reported as A_490_. Biomass by crystal violet and metabolic activity of biofilms formed on silicone discs under antimycotic challenge of 4 µg/mL are reported as A_590_ and A_490_, respectively. **c. Brightfield microscopy of biofilms.** Biofilms formed on glass slide chambers were challenged with antimycotic at 4 µg/mL were assessed by brightfield microscopy at 20x (100 µm scale bar) and 63x under oil (20 µm scale bar) magnification by dual Congo Red and Maneval’s stain. BioRender was used to create icons. One-way ANOVA with Dunnett’s correction for multiple comparisons was perfomed in GraphPad Prism. ** = p < 0.01, *** = p < 0.001, **** = p < 0.0001. FLC, fluconazole; C#, Sec14-directed antimycotic code. Created in BioRender. Kidwell, A. (2026) https://BioRender.com/h2v6r81

Sec14-directed SMIs attenuate *N. glabratus* protease activity *in vitro*.

Next, protease activity in *N. glabratus* CBS138 under antimycotic or SMI challenge was evaluated independently. Bulk *N. glabratus* cultures were diluted and spotted onto bovine serum albumin (BSA) protease detection agar containing antimycotic or SMI. Protease activity was followed by measuring the zone of hydrolysis over a 10-day period. All tested antimycotics attenuated protease secretion during the incubation period. However, C2 retained a longer duration of effect than C8, maintaining a significant reduction in protease activity until the end of the incubation period at 10 days (Figure 4a, b). Cell growth was also inhibited, as expected, under these conditions, shown in Supplementary Figure 2.

**Figure 4.**
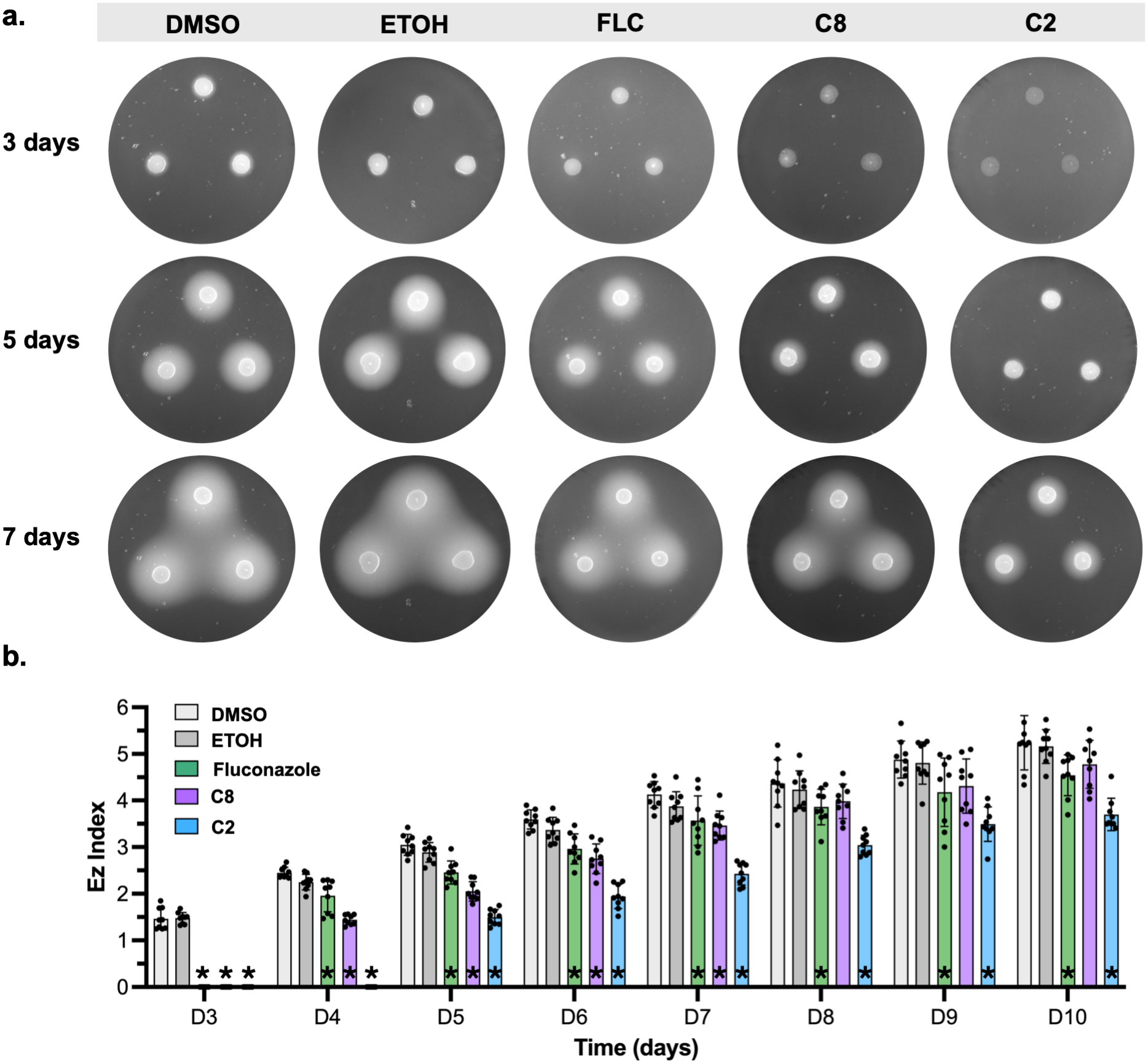
Sec14-directed antimycotics decrease extracellular protease activity in *N. glabratus* CBS138. **a. Qualitative secretion**. Protease secretion was detected by BSA-based detection agar and incubated at room temperature for up to 10 days. BSA cleavage is seen as an opaque halo around the center yeast spot. **b. Quantitative secretion**. Protease secretion was quantified by treatment group and time, represented as the Ez index. The Ez index equation is found in the supplementary material (Equation 1). One-way ANOVA with Dunnett’s correction for multiple comparisons was performed for statistical analysis, where (*) = p < 0.05. FLC, fluconazole; C#, Sec14-directed antimycotic code.

Sec14-directed SMIs elicit a secretory and vacuolar trafficking block in *N. glabratus*.

The secretory trafficking defect phenotype in Sec-deficient mutants is characterized by the pathognomonic accumulation of “Berkeley bodies,” aberrant double membrane enclosed cellular structures.^29^ In addition, Sec14 blockade has been shown to cause an endocytic trafficking block, leading to a halt of vacuolar traffic at the endosomal compartment, another phenotypic signature.^18^ To confirm the predicted mechanism, an *in vitro* phenotype assessment was performed using planktonic *N. glabratus* CBS138 treated with SMIs under transmission electron microscopy (TEM) and under pulse-chase labeling of vacuolar traffic. Growth kinetics were performed under the same culture conditions to validate the timing to the development of the phenotype in this model. Under challenge, growth stasis was achieved in all treatment groups up to 2 hours, which was the selected duration of treatment for phenotypic assessment (Supplementary Figure 3). By TEM, Sec14-directed SMI treated cells showed an abundance of aberrant Berkeley bodies (Figure 5a), as compared to mock treatment, which showed an expected cellular morphology with no detectable Berkeley bodies. This finding supported a secretory blockade elicited by SMIs in *N. glabratus*. Next, FM4-64 pulse-chase labeling of SMI-treated *N. glabratus* showed a stasis of vacuolar trafficking, with treatment groups showing a preponderance of endosomal localization at late chase timepoints (60 min), which otherwise essentially trafficked to the vacuole under mock treatment. Sec14-directed SMI NPPM481 served as a positive control reference, established to induce a vacuolar trafficking block in *S. cerevisiae*,^18^ and novel Sec14-directed SMIs performed similarly (Figure 5b, c). In treated cells that showed mixed endosomal/vacuolar or vacuolar localization, fragmented vacuoles were also observed (Figure 5b, arrow).

**Figure 5.**
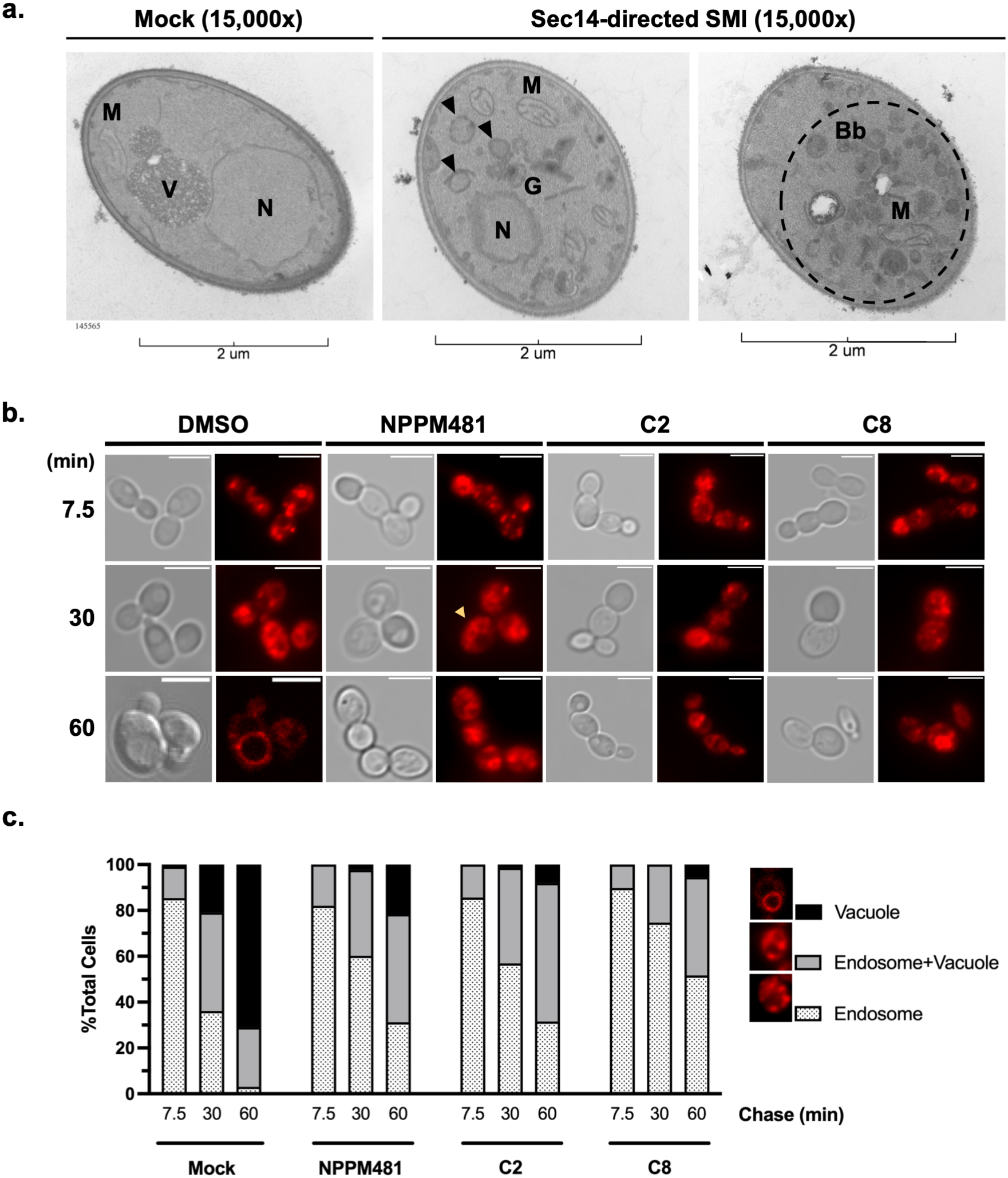
Sec14-directed antimycotics elicit a characteristic secretory and endocytic traffic defect phenotype in *N. glabratus* CBS138. **a. Transmission electron microscopy.** Cells under treatment were imaged by TEM with KMnO_4_ staining for membranes. **b. Imaging of FM4-64 labeling with time.** *N. glabratus* CBS138 was treated at 16 µg/mL, pulse labeled with FM4-64 dye, and chased with time at permissive temperature of 37°C. Imaged under DIC and TRITC channel; exemplar images shown. Completed in three independent trials. Scale bars shown are 5 µm. **c. Quantification of FM4-64 labeling with time.** Cells were scored from multiple fields as plasma membrane, vacuolar, endosomal and vacuolar, or endosomal only localization. Total cells pooled from three independent trials were as follows: **mock** 7.5 min (n = 232), 30 min (n = 144), 60 min (n = 196); **NPPM481** 7.5 min (n = 129), 30 min (n = 83), 60 min (n = 125); **C2** 7.5 min (n = 167), 30 min (n = 146), 60 min (n = 149); **C8** 7.5 min (n = 118), 30 min (n = 99), 60 min (n = 91). M, mitrochondria; V, vacuole; **▴**, fragmented vacuole; N, nucleus; G, Golgi apparatus; Bb (▴), Berkeley bodies.

Sec14-directed SMIs are predicted to be competitive inhibitors of the *N. glabratus* Sec14 lipid binding pocket.

To evaluate the feasibility of *N. glabratus* Sec14 as a target of SMIs, molecular docking was performed *in silico* for the top leads C2 and C8. The crystal structure of *S. cerevisiae* Sec14 bound to an identified inhibitor, NPPM481^18–20^ (PDB, 7zgc) was aligned to the *N. glabratus* Sec14 protein structure (AlphaFold, AF-P53989-F1), and a virtual docking grid was generated using the NPPM481 ligand position as a reference. From the virtual screen, 19 poses were written per ligand and clustered by geometry into four groups (Supplementary Figure 4). Of the highest frequency clusters, the top binding modes were displayed for C2 and C8 in comparison to the binding mode of NPPM481 (Figure 6a). Both SMIs are predicted to occupy the lipid binding pocket of Sec14; however, the binding modes are distinct from NPPM481, extending into a hydrophobic cleft of the lipid binding site. C8 is predicted to be bound largely by hydrophobic contacts with two π-π stacking interactions that involve both benzene rings. By contrast, C2 is predicted to be bound mostly by hydrophobic contacts with no π-π stacking interactions (Figure 6b). Therefore, the stronger activity of C8 demonstrated *in vitro* may be due to a higher affinity binding of C8 to *N. glabratus* Sec14, anchored by π-π stacking interactions at both ends of the ligand.

**Figure 6.**
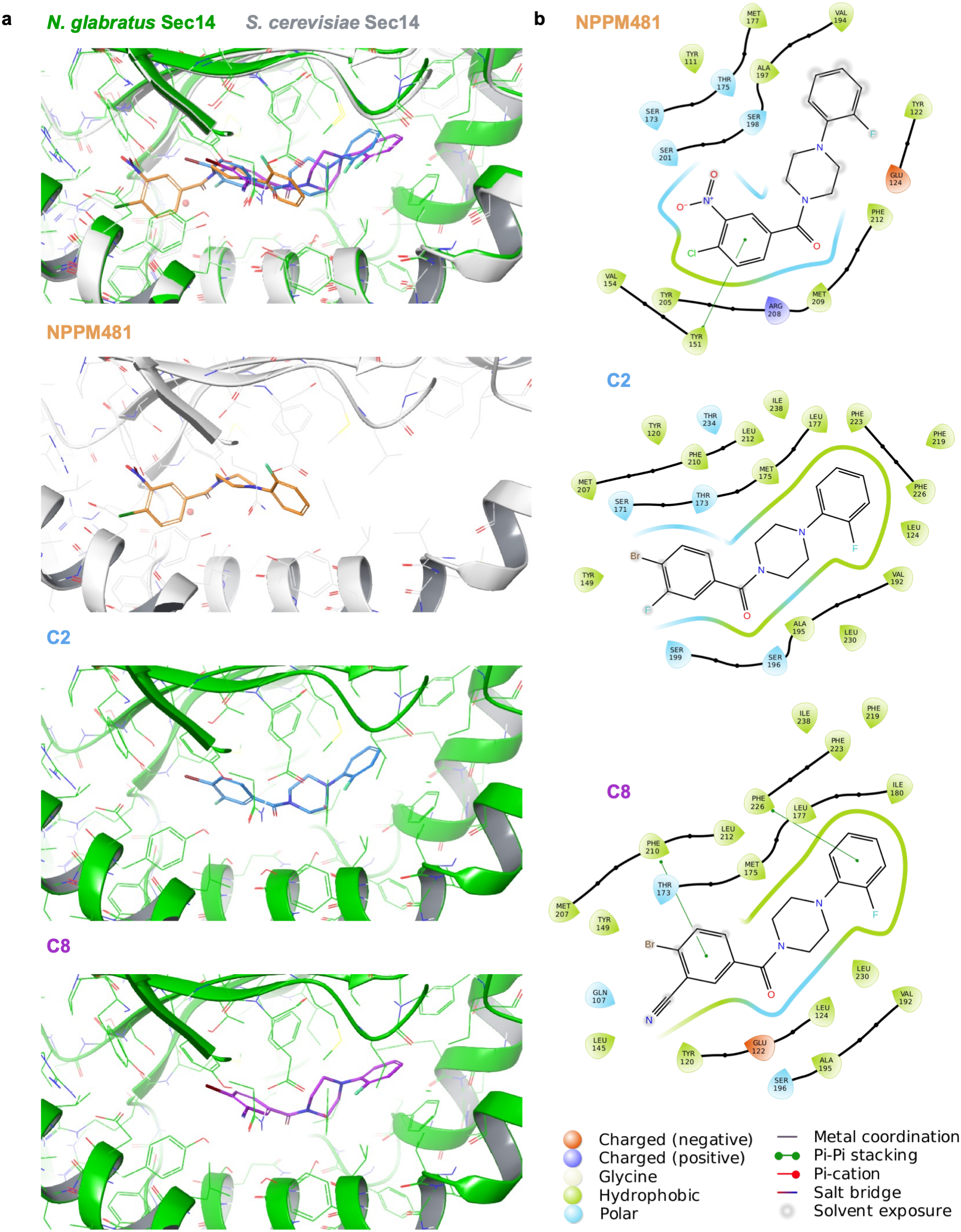
*In silico* ligand docking predicts novel Sec14-directed inhibitors bind the lipid binding pocket of *N. glabratus* Sec14 as putative competitive inhibitors. **a. 3D conformation**. The top binding poses of C2 and C8 are shown in the lipid binding pocket of Sec14 individually and in an overlay with the crystal structure of *S. cerevisiae* Sec14::NPPM481 (PDB 7zgc). **b. Ligand interactions**. The ligand interaction diagrams are shown for *S. cerevisiae* Sec14::NPPM481 and C2 and C8 docked to *N. glabratus* Sec14 (AF-P53989-F1).

## DISCUSSION

Secretory vesicular cargo is an important mediator of fungal virulence and antimycotic resistance. One rationale for this idea is that extracellular vesicles produced by biofilms are essential for the deposition of the thick, drug-sequestering biofilm matrix.^30,31^ Thus, the impact of candidate antimycotics on extracellular vesicular (EV) cargo has been highlighted recently by the preclinical trials of turbinmicin, also proposed to inhibit fungal Sec14.^13^ Turbinmicin inhibited biofilm EV cargo which was associated with reduced bulk biofilm biomass and matrix deposition *in vitro* and reduced fungal burden *in vivo* in rat central venous catheter biofilms.^14^ Similarly, this study found that novel Sec14-directed SMIs reduce *N. glabratus* CBS138 biofilm formation on abiotic surfaces such as silicone, polystyrene, and glass, supported by a reduction in biomass and biofilm metabolic activity. At a molecular level, the impact on biofilms is likely due to the proteomic profile of *Candida* EVs, which notably contain mannan-glucan enzymes, cell surface mannoproteins, and proteases.^32^ Turbinmicin-treated biofilms were shown to derange EV cargo mannan-glucan complex proteins, which explains the biofilm matrix structure deficits observed under turbinmicin treatment.^15^ In this study, biofilm biomass, biofilm metabolism, and the activity of extracellular proteases, including yapsin proteases, were all attenuated under Sec14-directed SMI pressure, which illustrates an additional anti-virulence property of the candidate Sec14 drug class.

Yapsin proteases are GPI-linked cell surface proteins established as mediators of biofilm formation, dissemination, and echinocandin resistance in *N. glabratus*. Deletion of yapsins (*Cgyps1-11Δ*) in *N. glabratus* was shown to reduce *N. glabratus* biofilm formation on abiotic surfaces with a reduction in bulk matrix mannan and glucan content. Yet, Yps1 replacement alone was sufficient to restore mannan and glucan content as well as remediate biofilm formation ability.^33^ The observation in this study that novel Sec14 inhibitors block biofilm formation inhibition and attenuate protease activity may thus be explained by EV cargo derangement that lowers yapsin content. Yapsin proteases are GPI-linked and hence depend on efficient endoplasmic reticulum to Golgi trafficking for cell surface localization. Sec14 inhibition formulates a plausible mechanism for this effect as an essential lipid transfer protein responsible for efficient membrane trafficking through the endosomal compartment to the cell surface (Figure 7).^10–12^ The role of yapsins in cell wall integrity and echinocandin susceptibility is also established, and thus, Sec14-directed SMIs may have synergistic potential in echinocandin-resistant isolates.^34^ Finally, yapsin inhibition may help prevent disease dissemination due to the established role of yapsins in immune evasion processes including the hydrolysis of host antimicrobial peptides^35^ and suppression of innate immune responses.^33^

**Figure 7.**
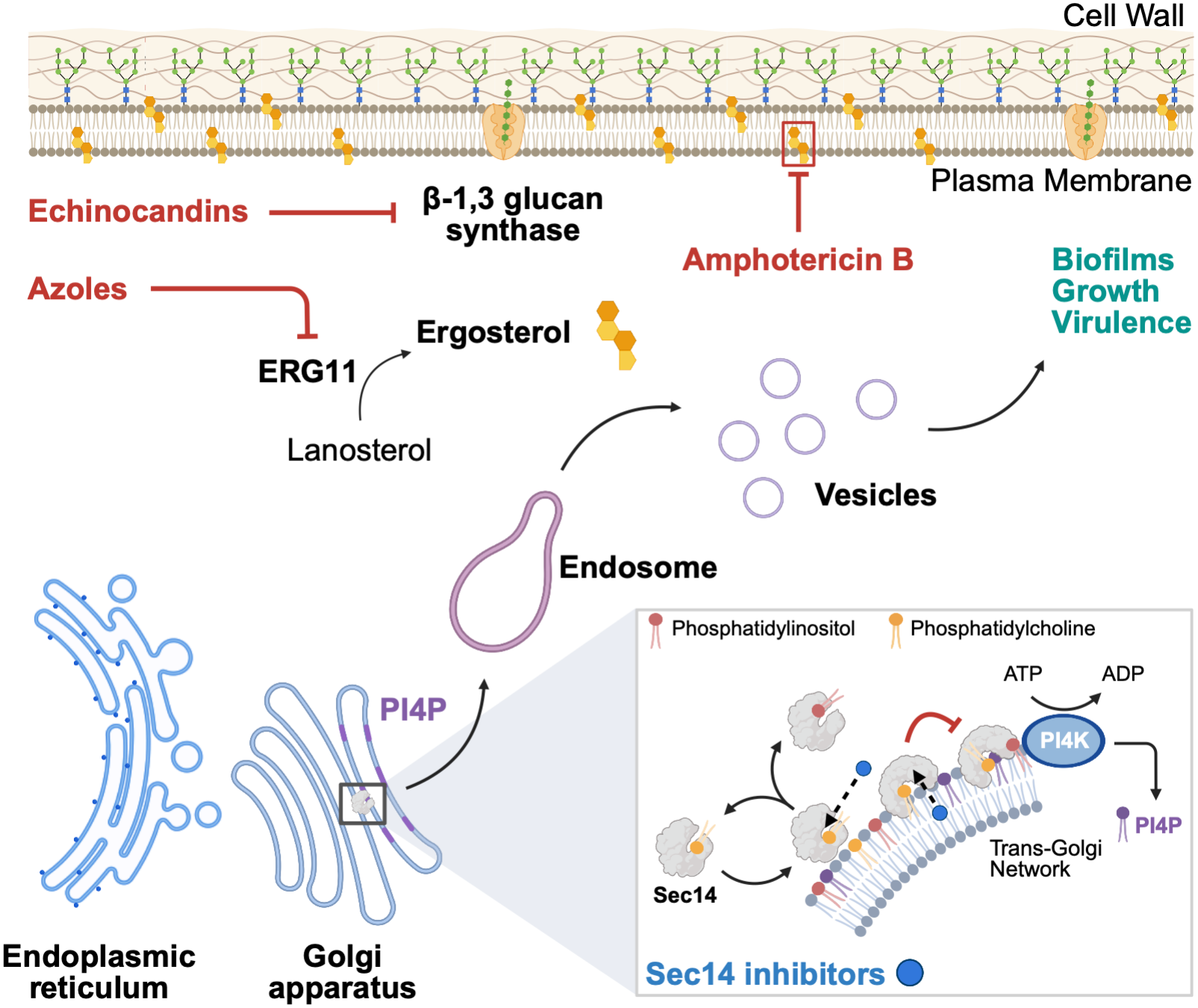
Sec14 inhibitors block biofilm formation, cell growth, and virulence processes by inducing stasis of Golgi cargo. Created in BioRender. PI4P, phosphatidylinositol-4-phosphate; PI4K, phosphatidylinositol-4-OH kinase; ATP, adenosine triphosphate; ADP, adenosine diphosphate. Created in BioRender. Kidwell, A. (2026) https://BioRender.com/3u995eb

Disruption of vacuolar trafficking through the endocytic pathway is also an advantageous antimycotic characteristic and similarly impacts antimycotic resistance and fungal virulence. In *C. albicans*, an endocytosis defective mutant was associated with aberrant biofilm morphology, increased cell wall stress, decreased hyphal formation, and decreased lethality in infected mammalian cells. Furthermore, it was found that the fungi with an endocytosis defect were unable to degrade tight junctions in host cells as is typical during invasion. This deficit was proposed to be a consequence of reduced protease activity,^36^ which was also seen in this study. Another report on an endocytosis defective *C. albicans* genetic model reproduced these findings yet also connected the endocytic blockade to an increased susceptibility to other antimycotics such as amphotericin B, fluconazole, and caspofungin, which is likely a consequence of increased cell wall stress.^37^ Finally, another study reports that endocytosis defective *C. albicans* can be avirulent, showing 100% survival among infected mice in models of disseminated candidiasis.^38^ Thus, the endocytic halt to the vacuolar compartment seen with Sec14 inhibitors is a potential means to combat treatment-resistant infections of enhanced virulence. In addition, these inhibitors may be able to prevent invasive processes by attenuating protease activity.

The dual fungistatic and anti-virulence properties of these inhibitors are promising treatment strategies for candidiasis cases with heightened treatment resistance and high mortality. Future studies will seek to establish *in vivo* SMI pharmacokinetics and effects on fungal disease burden. One current limitation is the hydrophobic nature of SMIs expected of compounds that occupy a lipid binding pocket. Thus, SMIs will require formulation for efficient intravenous dosing. Trials of common liposomal formulations will be investigated to optimize delivery.^39^

In conclusion, this study demonstrates the successful antimycotic targeting of *N. glabratus* Sec14 with small molecule inhibitors, which notably attenuate both protease activity and biofilm formation. Mechanistically, SMIs induce an *N. glabratus* phenotype consistent with a Sec14 blockade including Golgi cargo engorgement and disruption of vacuolar trafficking, both of which are valuable antimycotic attributes.

## METHODS

### Minimal Inhibitory/Fungicidal Concentration (MIC, MFC) Determination Assay

For MIC determination, the Clinical Laboratory Standards Institute (CLSI) standard M27 was followed with the highest concentration tested at 64 µg/mL.^40^ For MFC determination, the optically clear cultures at 48 hours were plated onto drug-free Yeast Peptone Dextrose (YPD) agar and allowed to grow at 35°C overnight. The MFC was defined as the concentration with no growth after plating. If growth was observed at the highest optically clear concentration (64 µg/mL), the MFC was written as >64 µg/mL.

### Endpoint Growth and Viability

Overnight *N. glabratus* CBS138 cultures were diluted to OD_600_ 0.01 (∼10^6^ cells/mL) using a WPA Biowave II spectrophotometer and incubated in the presence of antimycotic in liquid axenic culture with YPD medium for 48 hours, 25°C, shaking at 200 rpm. Endpoint OD_600_ and colony forming units per mL of culture were calculated. Colony forming units were quantified after 48-hour treatment in liquid culture by serial dilution and plating onto drug-free YPD plates followed by incubation at 35°C overnight. For experiments of viability, the OD_600_ was normalized to 0.1 prior to the colony forming unit assay. For OD_600_ dose-response curves, the IC_50_ was interpolated using GraphPad Prism and a sigmoidal-dose response format with a constraint of y = 0. IC_50_ is expressed as a mean with standard deviation of three trials completed on independent occasions. Statistical analysis was completed in GraphPad Prism by one-way ANOVA with Dunnett’s correction for multiple comparisons.

### Growth Kinetics

*N. glabratus* CBS138 was grown under challenge at 16 µg/mL (8xMIC) in YPD medium at 37°C, 225 rpm, and growth was followed by A_600_ with hourly sampling. Three trials were conducted with the mean and standard deviation shown. Computation and curve fitting was performed in GraphPad Prism.

### Biofilm Formation Assay

Overnight *C. glabrata* CBS138 cultures were diluted to 10^6^ cells/mL in RPMI 1640 medium (no bicarbonate, Sigma, R6504-10X1L) and allowed 90 minutes to adhere at 35°C, 0% CO_2_. After adherence, the biofilms were gently washed 2x in sterile DPBS and incubated for an additional 48 hours in prewarmed RPMI 1640 plus antimycotic or mock treatment at the indicated timepoint. Sterility controls (media only) were grown in parallel. At the experimental endpoint, biofilms were washed 2x in sterile DPBS to remove planktonic cells. For the 96-well polystyrene plate method, biofilms were cultured in 96-well plates (Fisher Scientific, Corning, 07-200-656) without agitation.^41,42^ For formation on silicone/PTFE discs (Sigma, Supelco, 29039-U), the biofilms were formed on discs in suspension in 12-well plates gently agitated on an orbital shaker at level 1 (Marshall Scientific, Scilogex MX-M, SCI-822000049999) throughout.^7^

### Crystal Violet Assay for Biofilm Biomass

Biofilms were fixed for 15 minutes in 100% methanol at room temperature. Then, biofilms were incubated with 0.2% crystal violet (Sigma, C0775-25G) for an additional 20 minutes at room temperature. Biofilms were subsequently washed in ddH_2_O. Ethanol (100%) was then added to solubilize crystal violet for an incubation period of at least 10 minutes at room temperature. A_590_ was the readout, blanked to the sterility control.^42^

### XTT Assay for Biofilm Metabolism

An XTT/menadione working solution was prepared such as to achieve a final concentration of XTT (ThermoFisher, Invitrogen, X6493) 0.0125 mg/mL and menadione (Sigma, M5625-25G) 100 µM per well with sterile DPBS as the solvent. Biofilms were incubated for 1 hour with the XTT/menadione solution. Endpoint A_490_ was the readout, blanked to the sterility control.^43,44^

### Growth Inhibition by Spot Assay

*N. glabratus* CBS138 was diluted to OD600 = 0.1 (∼10^7^ cells/mL), then serially diluted 10^-1^ to 10^-7^. The serial dilutions were subsequently spotted 5 µL/spot onto antimycotic-containing or mock YPD agar. Growth was followed up to 10 days at room temperature.

### Extracellular Protease Activity Detection

*N. glabratus* CBS138 extracellular protease activity was detected following the method described with a few modifications.^45^ Protease detection agar was prepared as 2% bacteriologic agar, 1.17% yeast carbon base, 0.01% yeast extract, 0.2% bovine serum albumin (BSA), 2% dextrose, and 8 µg/mL drug or mock at pH 5.0. An overnight starter culture was expanded in YPD medium for at least one doubling time and diluted back to OD_600_ 0.1 then challenged with drug or mock at 8 µg/mL cultures 2 hours, 35°C, shaking at 250 rpm. Next, the cultures were diluted back to OD_600_ 0.1 and spotted 10 µL per spot on protease detection agar containing drug at the same concentration. Zones of hydrolysis were assessed daily for up to 10 days at room temperature.

### Transmission Electron Microscopy

TEM staining protocol follows Mayer et al with some modifications, advised by the technical expertise of Stanislov Vitha, PhD (Microscopy and Imaging Center, Texas A&M University).^46^ *N. glabratus* CBS138 5 mL cultures were treated with antimycotic (C2) or mock (DMSO) at 50 µM (∼8xMIC) in YPD medium for 2 hours under a cell load of OD_600_ 0.1 (∼10^7^ cells/mL), at 35°C, 250 rpm. Cells were immediately spun down at 750xg, 3 min, room temperature, and the media was aspirated. Then, 1 mL of sodium cacodylate fixative (0.1 M sodium cacodylate, 1 mM CaCl_2_, 3% glutaraldehyde, pH 7.2) was added per sample at room temperature for 30 min. The samples were then shifted to 4°C for overnight fixation. Cells were spun 3 min, 800xg and washed twice with sodium cacodylate buffer (0.1 M sodium cacodylate, 1 mM CaCl_2_, pH 7.2). Cells were then stained with 4% KMnO_4_ and microwaved at 40 s, 650 W for two iterations. Then, cells were washed four times with ddH_2_O, 5 min, 800xg. The supernatant was removed, and the sample was placed on ice and embedded in 2% agar. Samples were cut with razor blades into 1 mm pieces for processing. Then, samples were loaded in the Leica EM-TP processor basket for epoxy resin infiltration. Spurr/Quetol epoxy was used. The protocol included successive infiltration with an epoxy:acetone mix and stepwise increasing %resin at 30, 50, 70, 90, and 100% for 15 min, agitation speed 3, and 10 s pauses. The samples were then transferred to BEEM capsules and polymerized in a block of Spurr’s resin at 60°C for 2 days. After polymerization, the samples were cut by ultramicrotomy (Leica UC7 and Leica UC Anuity) into ∼50 nm sections and collected on 300 mesh copper grids. Samples were then stained with uranyl acetate and lead citrate for imaging on the JEOL 1200 EX TEM.

### Brightfield Microscopy

For brightfield microscopy studies, biofilms were prepared on glass chamber slides as described in the biofilm formation section (Ibidi, 80381). Treated biofilms with either antimycotic or mock were then stained with Congo Red (Carolina Biological, 855363) and Maneval’s modified stain (Carolina Biological, 873785) following the method described.^47^ Biofilms were visualized on a Axio Imager.M2 Motorized Upright Microscope. Image processing was conducted in FIJI.^48^

### Vacuolar Trafficking

An FM4-64 pulse-chase labeling protocol was followed as described with a few modifications.^18^ *N. glabratus* CBS138 was expanded in YPD from a saturated overnight culture at 37°C, 225 rpm for at least one doubling time. Then, *N. glabratus* CBS138 was diluted back to A_600_ 0.1 (∼10^7^ cells/mL). The adjusted cell density was subsequently challenged with antimycotic at 16 µg/mL (8xMIC) for 2 hours, 37°C, 225 rpm. After challenge, cells were centrifuged 2500xg, 1 min, 4°C and resuspended in 10 µM FM4-64 (ThermoFisher, Invitrogen, T13320) in YPD medium, 15 min, on ice. Next, cells were washed in ice-cold YPD x2 and resuspended in ice-cold YPD on ice. Samples were chased for 7.5, 30, and 60 min timepoints at the permissive temperature of 37°C. After the chase, the cells were spun 2500xg 1 min, 4°C, and the “stop cocktail” was added at 1 mL (minimal medium, NaN_3_ 1 mM, NaF 1 mM). One drop of cell suspension was mounted onto concanavalin A (MedChemExpress, HY-P2149) 0.5 mg/mL coated coverslips and glass slides. Cells were immediately imaged by confocal microscopy under the DIC and TRITC channels on the Nikon Eclipse Ti2. Cells were scored as plasma membrane, endosome, endosome and vacuole, or vacuolar localization only using FIJI^48^ image analysis software.

### Ligand Docking

Schrodinger Grid-based Ligand Docking with Energetics (GLIDE, version Schrodinger 2026-4) was used to dock Sec14 inhibitors to the *N. glabratus* Sec14 protein (AlphaFold, AF-P53989-F1). The protein was prepared using the Protein Preparation Wizard. Protonation states were generated at pH 7.40 using PROPKA and the OPLS4 force field, and the heavy atom RMSD convergence threshold was set at 0.3 Å. Small molecule inhibitors were imported into Schrodinger as SMILES entries and prepared using LigPrep with the OPLS4 force field. To generate ionized compounds and generate tautomers, Epik was utilized at a target of pH 7.0 ± 2.0. The binding site was defined using a receptor grid, set on the centroid of the co-crystallized ligand of *S. cerevisiae* Sec14::NPPM481 (Protein Data Bank (PDB), 7zgc) after alignment to the *N. glabratus* Sec14 protein. No constraints were applied. Ligand docking was performed in standard precision mode with flexible ligand sampling, and up to 20 poses were written per ligand. Binding conformations were clustered per ligand by atomic RMSD in four clusters using the Conformer Cluster tool. Unless otherwise noted, standard settings were applied. Top representative binding modes were selected per ligand from the highest frequency cluster and pose nearest the centroid. Ligand interactions are shown with a cutoff of 4 Å.

### Resistance by Serial Passage

Yeast were prepared as in CLSI M27 guidelines for an MIC broth microdilution test assay in three trials per SMI. In subsequent passages, the MIC well was passaged iteratively under the same conditions. MICs at passage were plotted per compound using GraphPad Prism.

### Antimycotic Source and Reconstitution

Sec14-directed small molecule inhibitors were validated and donated by the laboratory of Sameh Abdelwahed, PhD according to the synthesis methods described, and the structures were confirmed by NMR as reported.^24,25^ Supplemental stocks were obtained from ENAMINE. Compounds were reconstituted from dry powder at 25 mM in DMSO for long-term storage at -80°C in dark amber vials. Fluconazole was obtained from Sigma (PHR1160-1G), reconstituted in ETOH, stored long-term at -20°C in dark amber vials. Voriconazole was obtained from MedChemExpress (HY-76200), reconstituted in DMSO, and stored long-term at -20°C in dark amber vials. Chemical structures were drawn using ChemDraw 23.0.1.

### Yeast Maintenance

*N. glabratus* CBS138 was obtained from the American Type Culture Collection (ATCC 2001) as a lyophilized stock and rehydrated for propagation. *N. glabratus* cultures were expanded either on YPD agar or YPD medium, immediately prior to experimentation. *N. glabratus* cultures were also kept on CHROMagar Candida Plus (DRG International, CA242), identified by a mauve appearance, for internal validation purposes.

### Statistical Analysis and Graphing

All statistical analysis, curve fitting, and graph generation was performed in GraphPad Prism 11. Curve fitting for inhibitory assays used a sigmoidal dose response format, and IC_50_ was interpolated. Curve fitting for growth kinetics was fit to a nonlinear logistic growth format. For statistical comparisons, a one-way ANOVA with Dunnett’s correction was performed.

## AUTHOR CONTRIBUTIONS

Ashley Kidwell participated in the design, execution, and analysis of the experiments and wrote the original manuscript. Alexa Espitia, Sahiti Lanke, and Kate Popejoy participated in the execution of experiments including growth kinetics and serial passage. Carolyn Cannon supervised experiments reported in this manuscript.

## ACKNOWLEDGEMEMTS

We thank Adam Nock, PhD, Jason Huntley, PhD, Jim Samuel, PhD, and Erin Van Shaik, PhD at Texas A&M University Naresh K. Vashist College of Medicine, Department of Microbial Pathogenesis and Immunology for laboratory resource sharing and equipment usage.

The use of Texas A&M University Microscopy and Imaging Center Core Facility (RRID: SCR_022128) is acknowledged for transmission electron microscopy studies. The authors also acknowledge the assistance of the Image Analysis Laboratory, Texas A&M College of Veterinary Medicine & Biomedical Sciences (RRID: SCR_022479) for brightfield microscopy studies. Additionally, portions of this research were conducted with the advanced computing resources provided by Texas A&M High Performance Research Computing.

Finally, research reported in this publication was supported by the National Institute Of Allergy And Infectious Diseases of the National Institutes of Health under Award Number F30AI189067. The content is solely the responsibility of the authors and does not necessarily represent the official views of the National Institutes of Health.

## DATA AVAILABILITY

All experimental data produced in this study is included in this article and the supplementary material. Individual MIC values are included in Supplementary Tables 2-4.

