## Supplementary Material for "Novel Small Molecule Inhibitors of a Fungal Lipid Transfer Protein Block *Nakaseomyces glabratus* Growth and Persistence *In Vitro*"

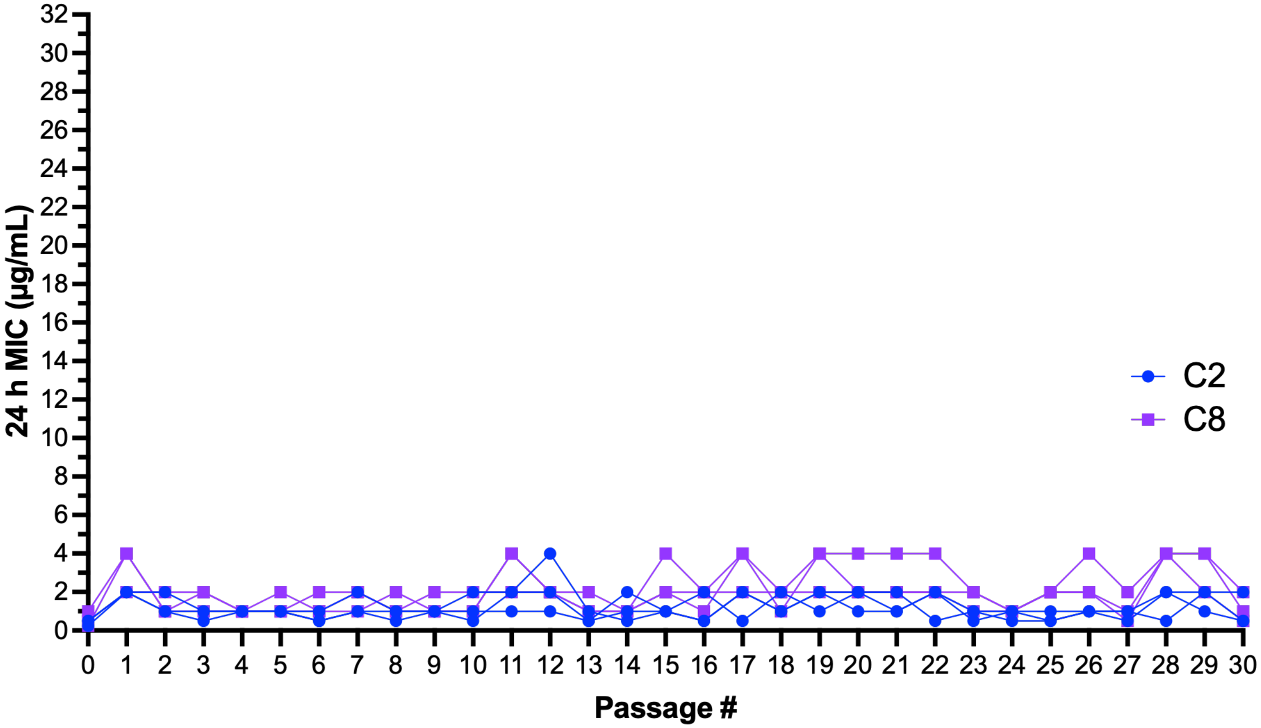



**Supplementary Figure 1**. *N. glabratus* CBS138 under serial passage with Sec14-directed SMIs. Cells were passaged according to CLSI M27 guidelines with the subsequent passage inoculum taken from the MIC well.

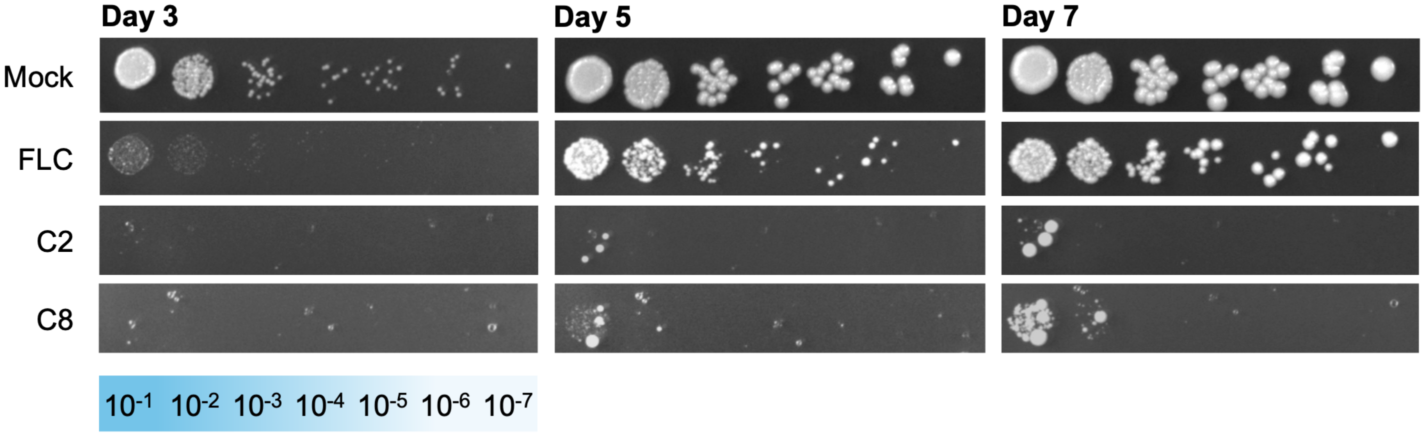


**Supplementary Figure 2.** Growth of *N. glabratus* CBS138 spotted onto YPD agar containing antimycotic or mock at 8 μg/mL followed at room temperature over several days.

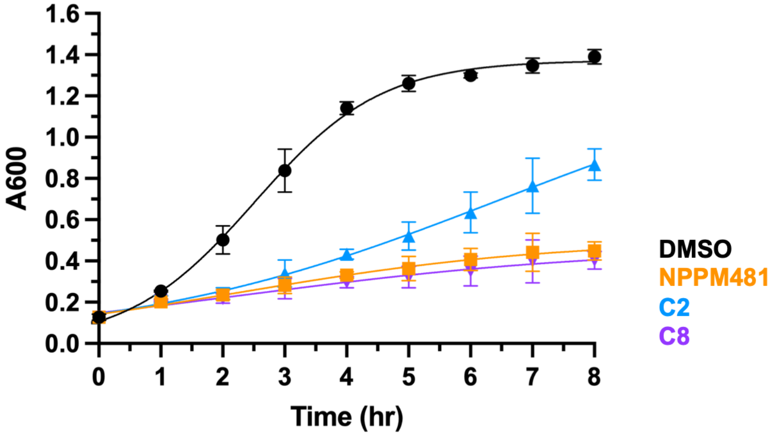


**Supplementary Figure 3.** Growth kinetics of *N. glabratus* CBS138 under vacuolar trafficking assay conditions (16 µg/mL or mock). A600 was tracked with incubation under treatment at $37^{o}C$ in YPD medium to validate the timing to growth stasis and cellular trafficking defects.

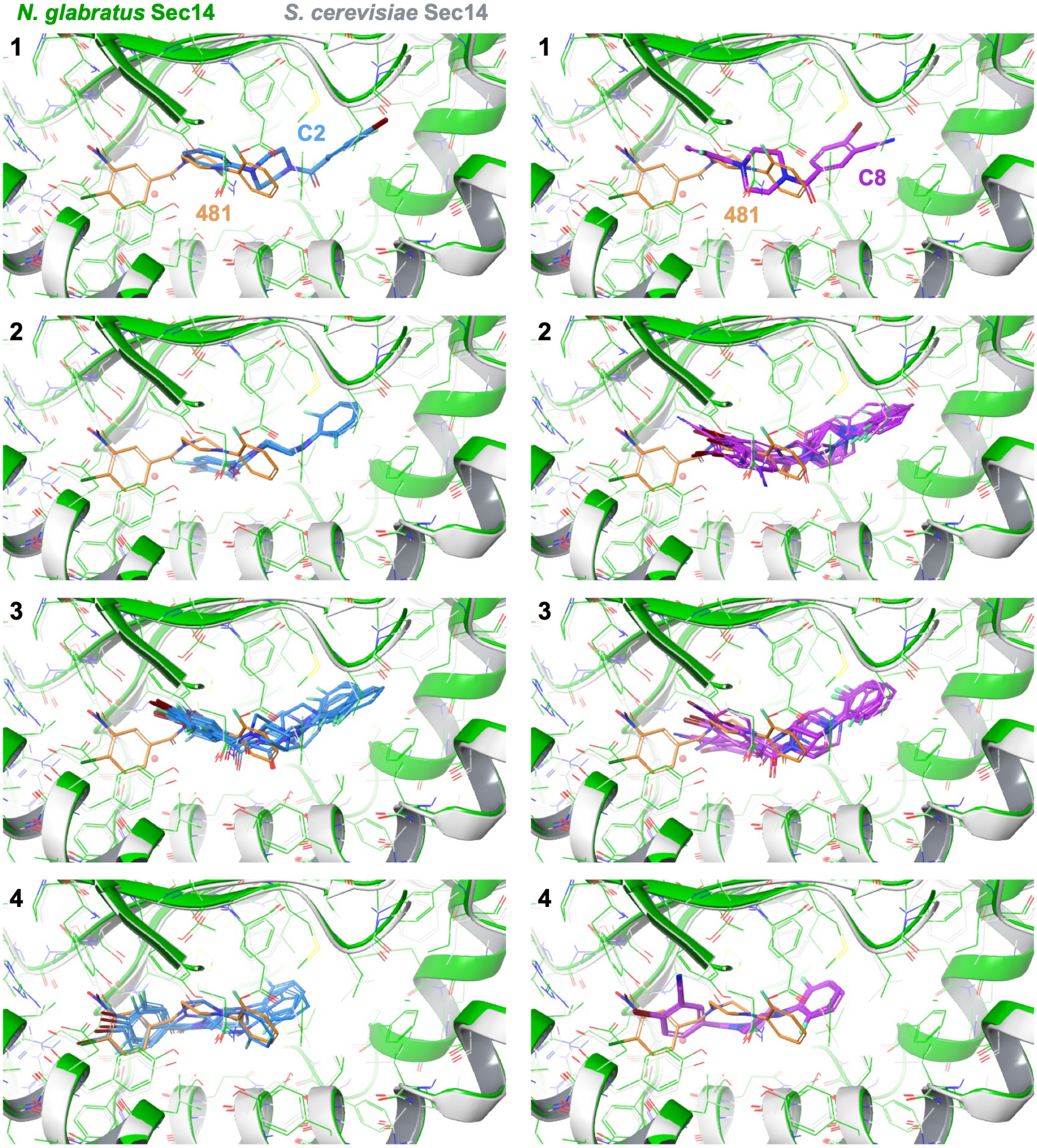


**Supplementary Figure 4.** Binding pose clusters for Sec14-directed inhibitors are shown. Protein structures imported from AlphaFold (N. glabratus Sec14, AF-P53989-F1) and PDB (*S. cerevisiae* Sec14::NPPM481, 7zgc).

| Compound ID | Structure | IUPAC Name | Activity |
|---|---|---|---|
| C1 | 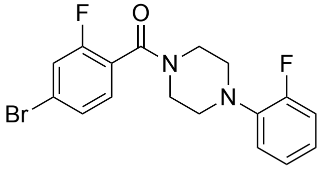  | (4-bromo-2-fluorophenyl)(4-(2-fluorophenyl)piperazin-1-yl)methanone | + |
| C2 | 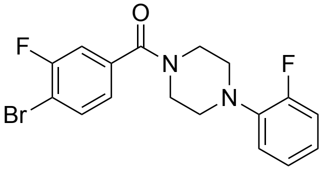  | (4-bromo-3-fluorophenyl)(4-(2-fluorophenyl)piperazin-1-yl)methanone | ++ |
| C3 | 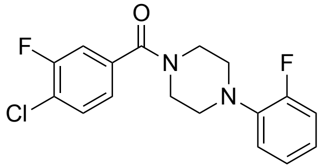  | (4-chloro-3-fluorophenyl)(4-(2-fluorophenyl)piperazin-1-yl)methanone | + |
| NPPM481 (C4) | 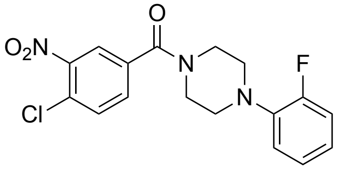  | (4-chloro-3-nitrophenyl)(4-(2-fluorophenyl)piperazin-1-yl)methanone | +++ |
| C5 | 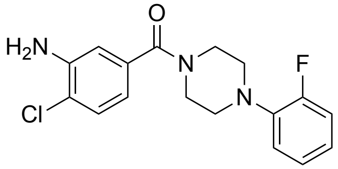  | (3-amino-4-chlorophenyl)(4-(2-fluorophenyl)piperazin-1-yl)methanone | - |
| NPPM244 (C6) | 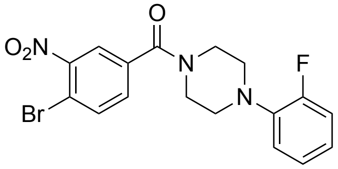  | (4-bromo-3-nitrophenyl)(4-(2-fluorophenyl)piperazin-1-yl)methanone | +++ |

| | | | |
|---|---|---|---|
| C7 | 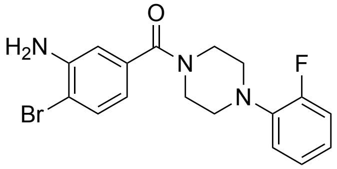  | (3-amino-4-bromophenyl)(4-(2-fluorophenyl)piperazin-1-yl)methanone | - |
| C8 | 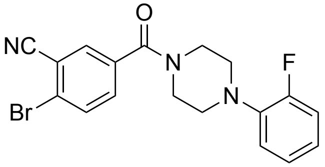  | 2-bromo-5-(4-(2-fluorophenyl)piperazine-1-carbonyl)benzonitrile | +++ |
| C9 | 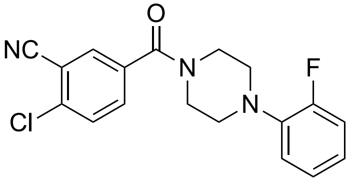  | 2-chloro-5-(4-(2-fluorophenyl)piperazine-1-carbonyl)benzonitrile | ++ |
| C10 | 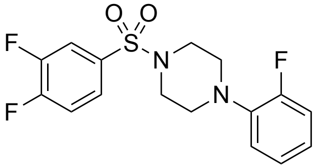  | 1-((3,4-difluorophenyl)sulfonyl)-4-(2-fluorophenyl)piperazine | - |
| C11 | 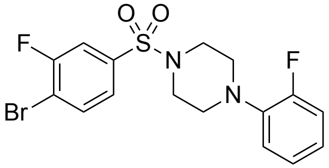  | 1-((4-bromo-3-fluorophenyl)sulfonyl)-4-(2-fluorophenyl)piperazine | - |

**Supplementary Table 1.** Compound structure and activity against *N. glabratus* CBS138 *in vitro*. Synthesis and NMR spectra reported here.[24,25]

| **Compound** | **48 h MIC (µg/mL)** | | | | | | **Mode MIC (µg/mL)** | **Mode MFC (µg/mL)** |
| --- | --- | --- | --- | --- | --- | --- | --- | --- |
| Fluconazole | 2 | 2 | 4 | | | | 2 | >64 |
| Voriconazole | 0.0625 | <0.0313 | 0.0313 | | | | <0.0625 | |
| NPPM481 (C4) | 4 | 4 | 4 | | | | 4 | |
| NPPM244 (C6) | 4 | 4 | 4 | 8 | 2 | | 4 | >64 |
| C1 | 16 | 16 | 16 | | | | 16 | |
| C2 | 8 | 8 | 8 | 8 | 8 | 4 | 8 | >64 |
| C3 | 16 | 16 | 8 | | | | 16 | |
| C8 | 4 | 8 | 4 | 4 | 4 | | 4 | >64 |
| C9 | 8 | 8 | | | | | 8 | |
| C10 | >64 | | | | | | >64 | |
| C11 | >64 | | | | | | >64 | |

**Supplementary Table 2.** Independent trials of CLSI M27 MIC assay *N. glabratus* CBS138 (48 h).

| **Compound** | **24 h MIC (µg/mL)** | | | **Mode MIC (µg/mL)** |
| --- | --- | --- | --- | --- |
| Fluconazole | 2 | 2 | 2 | 2 |
| NPPM244 | 0.5 | 1 | 1 | 1 |
| NPPM481 | 2 | 2 | 2 | 2 |
| C2 | 1 | 2 | 2 | 2 |
| C8 | 1 | 2 | 2 | 2 |

**Supplementary Table 3.** Independent trials of CLSI M27 MIC assay *N. glabratus* CBS138 (24 h).

| **Compound** | **%Inhibition** |
| --- | --- |
| NPPM481 (C4) | 97% |
| C5 | -2% |
| NPPM244 (C6) | 99% |
| C7 | 14% |

**Supplementary Table 4.** *In vitro* screening of additional Sec14-directed SMIs against *N. glabratus* CBS138 clamped at 25 µM. Samples were prepared as in the endpoint growth methods. Percent inhibition was measured as a percentage of the mock treatment group (Equation 2).

### Equations

$$(1) \quad Ez = \frac{Diameter\ of\ hydrolysis\ zone}{Diameter\ of\ colony}$$

$$(2) \quad \%\ Inhibition = \frac{Mock\ OD_{600} - Treated\ OD_{600}}{Mock\ OD_{600}} * 100\%$$
